# A viral noncoding RNA rewires the host transcriptome through trans-splicing

**DOI:** 10.64898/2026.12.23.776345

**Authors:** Mario Marino, Andrew Patterson, McKenna Reale, Pearl Zhou, Olga Vladimirova, Samantha S. Soldan, Troy E. Messick, Tuna Toptan, Amber R.N. Abbott, Hsin-Yao Tang, Anneliese Faustino, Jayamanna Wickramasinghe, Kavitha Sarma, Patrick S. Moore, Yuan Chang, Kevin Tsai, Alexander M. Price, Paul M. Lieberman, Noam Auslander

## Abstract

Viral-host chimeric RNAs have been implicated in diverse human diseases, yet their formation has been largely attributed to viral genome integration or cap-snatching. Here, using long-read direct RNA sequencing and de novo transcript reconstruction across models of Epstein-Barr virus (EBV) reactivation, we uncover widespread trans-splicing driven by *BHLF1*, a viral noncoding RNA whose exceptional abundance during lytic infection has remained poorly understood. A single *BHLF1* splice acceptor enables the formation of circular RNAs and numerous viral-viral and host-viral fusion transcripts. *BHLF1* accumulates at nuclear speckles, reorganizing these RNA-processing compartments. Expression of a *BHLF1* RNA containing this acceptor is sufficient to recapitulate trans-splicing, with fusion formation disrupted by spliceosome inhibition or acceptor-site mutagenesis. Viral-host fusion events exhibit marked cell-type specificity and are associated with greater transcript isoform complexity, encompassing disease-relevant genes such as *MS4A1* (CD20) in Burkitt lymphoma and *MDM2* in gastric carcinoma, with accompanying protein changes consistent with potential tumor-promoting effects. Our findings uncover a previously unrecognized mechanism by which viruses exploit the host spliceosome to remodel cellular RNA independently of viral genome integration.

## INTRODUCTION

Viruses exploit diverse RNA-processing mechanisms to expand the coding and regulatory potential of their compact genomes and reprogram host gene expression during infection^1^. Epstein-Barr virus (EBV), a ubiquitous gamma-herpesvirus that establishes lifelong latent infection in more than 90% of the population^2,3^, exemplifies this transcriptional complexity. EBV alternates between a latent state where viral gene expression is restricted and a lytic cycle in which a coordinated transcriptional cascade drives viral DNA replication and virion production^4,5^. EBV is associated with a wide spectrum of malignancies, including Burkitt lymphoma, Hodgkin lymphoma, nasopharyngeal carcinoma, and gastric carcinoma^6,7^ and more recently has been associated with multiple sclerosis^8^ and other autoimmune diseases^9^. Its ability to persist across diverse cellular environments, transition between latent and lytic states, and contribute to human disease relies on tightly regulated viral and host transcriptional programs^10–12^.

Among the most abundant RNAs expressed in lytic reactivation are *BHLF1* and *LF3*, two GC-rich repetitive transcripts originating upstream of the two copies of the lytic origin of replication (oriLyt)^13–15^. Although *BHLF1* is predominantly expressed as an unspliced transcript, noncanonical back-splicing generates circular RNA (circRNA) from this locus^16,17^. While the functions of circular RNAs are not fully characterized, they are implicated in miRNA sponging, transcriptional regulation, and interactions with RNA-binding proteins^18^. Recent studies reveal extensive diversity in both linear and circular EBV transcripts^13,19^, but their dynamics during lytic reactivation and the contributions of known or novel transcripts to this diversity remain largely unexplored. RNA splicing is a major source of transcript diversity, with cell-type-specific variations in splicing linked to autoimmune and inflammatory disease risk^20^. Beyond conventional cis-splicing, mammalian cells can also use trans-splicing to expand transcript diversity by generating functional chimeric RNAs^21^. Viral-host chimeric RNAs have been implicated in human disease, with their formation largely attributed to viral DNA integration and cap-snatching^22,23^. Whether viral RNAs can directly exploit the host splicing machinery to generate viral-host chimeric transcripts independently of viral genome integration remains largely unexplored.

Using high-depth long-read RNA sequencing and de novo transcript reconstruction across latent and lytic EBV infection models, we identify a previously unrecognized mechanism of viral–host chimeric RNA formation. We show that the expansion of transcript diversity during lytic reactivation is predominantly driven by *BHLF1*, in which a single splice acceptor enables the formation of circular RNA isoforms and numerous viral-viral and host-viral fusion transcripts. *BHLF1* RNA localizes to nuclear speckles, and fusion formation depends on spliceosome activity. Ectopic expression of BHLF1 or circBHLF1 in EBV-negative cells is sufficient to drive host-viral fusion formation, which is disrupted by mutation of the splice acceptor. Fusion partner selection is cell-type-specific and associated with transcript isoform diversity beyond transcript abundance. Cell-specific fusions involve biologically relevant genes, including *MS4A1* (CD20) in Burkitt lymphoma cells and *MDM2* in EBV-negative gastric carcinoma cells, with accompanying changes in protein abundance consistent with potential tumor-promoting effects. Together, our findings establish *BHLF1*-mediated trans-splicing as a mechanism by which a single viral noncoding RNA exploits the host splicing machinery to generate widespread chimeric transcripts and diversify viral and human transcriptomes independently of viral genome integration.

## RESULTS

### BHLF1 and LF3 drive transcriptional diversification during lytic reactivation

The EBV transcriptome has been characterized using short-read sequencing methods and, more recently, long-read approaches based on alignment to reference genomes^17,19,24,25^. To further investigate EBV transcriptional complexity without relying on predefined reference annotations, we developed a de novo transcript reconstruction and quantification pipeline. Specifically, we utilized RNA-Bloom2^26^ to generate a unique set of EBV transcript contigs for each sample, followed by construction of a reference set of junctions incorporating both exact-match and secondary alignments (methods). We applied this approach to Oxford Nanopore direct RNA sequencing data from EBV-positive control and reactivated cells in two models: SNU-719 gastric carcinoma cells treated with decitabine (DCB) and MUTU-I Burkitt lymphoma cells treated with sodium butyrate (NaB) and 12-O-tetradecanoylphorbol-13-acetate (TPA)^27,28^.

Consistent with widespread chromatin de-repression during lytic reactivation, lytic induction produced a marked increase in viral transcriptional diversity, reflected by the number of distinct EBV transcript contigs identified (rank-sum p = 0.028, **Fig. 1a**). This increase was robust across different contig clustering parameters (Fig. S1a). We next explored the origin of these transcripts, by counting unique contigs mapped to each EBV region. Across both reactivation models, the increase in transcript diversity was predominantly driven by contigs mapping to *BHLF1* and *LF3* (**Fig. 1b),** two viral transcripts linked to the origins of lytic cycle DNA replication^11^. Whereas read abundance increased broadly across the viral genome following lytic induction, transcript diversification was concentrated at *BHLF1* and *LF3*, suggesting that increased transcription alone does not account for this pattern (Fig. 1b, Fig. S1b).

**Fig. 1.**
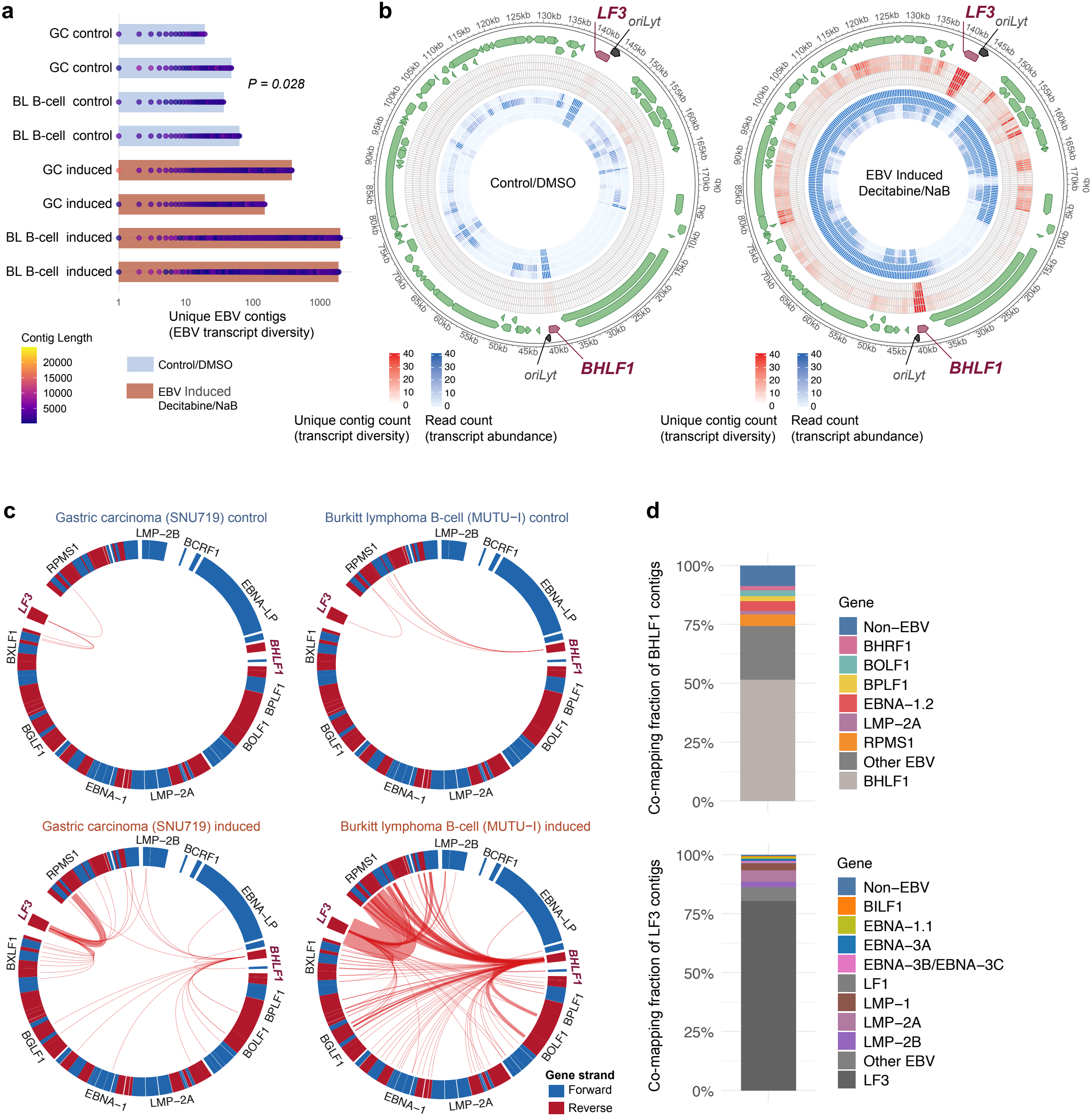
The viral noncoding RNA loci *BHLF1* and *LF3* account for the expansion of EBV transcript diversity during lytic reactivation. **(a)** Number of distinct (clustered at 95% similarity) assembled contigs in latent versus lytic gastric carcinoma (GC, SNU-719 induced with DCB) and Burkitt lymphoma B-cell (MUTU-I, induced with NaB/TPA) cells. **(b)** Counting unique contigs mapped to each EBV genomic locus (red heatmap) shows increase driven by *LF3* and *BHLF1* upon lytic induction (right panel) as compared with control (left panel). Counting reads mapped to each EBV locus (blue heatmaps) reveals a broad increase across multiple genes upon lytic induction. Internal rings represent GC, SNU-719 cells and external rings represent Burkitt lymphoma MUTU-I B-cells. **(c)** Circos plot showing contigs co-mapped between LF3/BHLF1 and other EBV genes, with line width representing the number of co-mapped contigs; blue indicates forward orientation and red indicates reverse. **(d)** Stacked bar plots showing the proportion of contigs co-mapping with EBV genes for *BHLF1* and *LF3* in induced cells.

To characterize the transcript structures underlying this diversification, we examined the genomic regions co-mapping with *LF3* and *BHLF1* contigs. Following lytic induction, contigs from both loci contained sequences mapping to numerous additional regions across the EBV genome, suggesting the formation of noncanonical transcript structures (**Fig. 1c**). Although many *LF3* contigs included sequences from noncanonical regions, such as fusions with *RPMS1*, manual inspection showed that most contained only small portions of *LF3* or were supported by low-quality reads. In contrast, *BHLF1* produced long, consistently supported contigs, many of which mapped to other EBV genes (**Fig. 1d**). Strikingly, a subset of *BHLF1* contigs also contained sequences mapping to the human genome, suggesting that *BHLF1*-mediated transcript diversification extends beyond the viral transcriptome to generate human-viral chimeric RNAs.

### A single BHLF1 splice acceptor enables widespread viral-viral and host-viral transcript diversification

To determine the origin of *BHLF1* transcript diversity, we examined the genomic coordinates and read coverage of noncanonical *BHLF1*-containing transcripts. Remarkably, all examined noncanonical transcripts converged on a common splice acceptor internal to the full-length *BHLF1* transcript (**Fig. 2a,b**), corresponding to a previously reported circBHLF1 splice acceptor site^16,17^, located immediately upstream of the G-rich NotI repeat region (**Fig. 2a**).

**Fig. 2.**
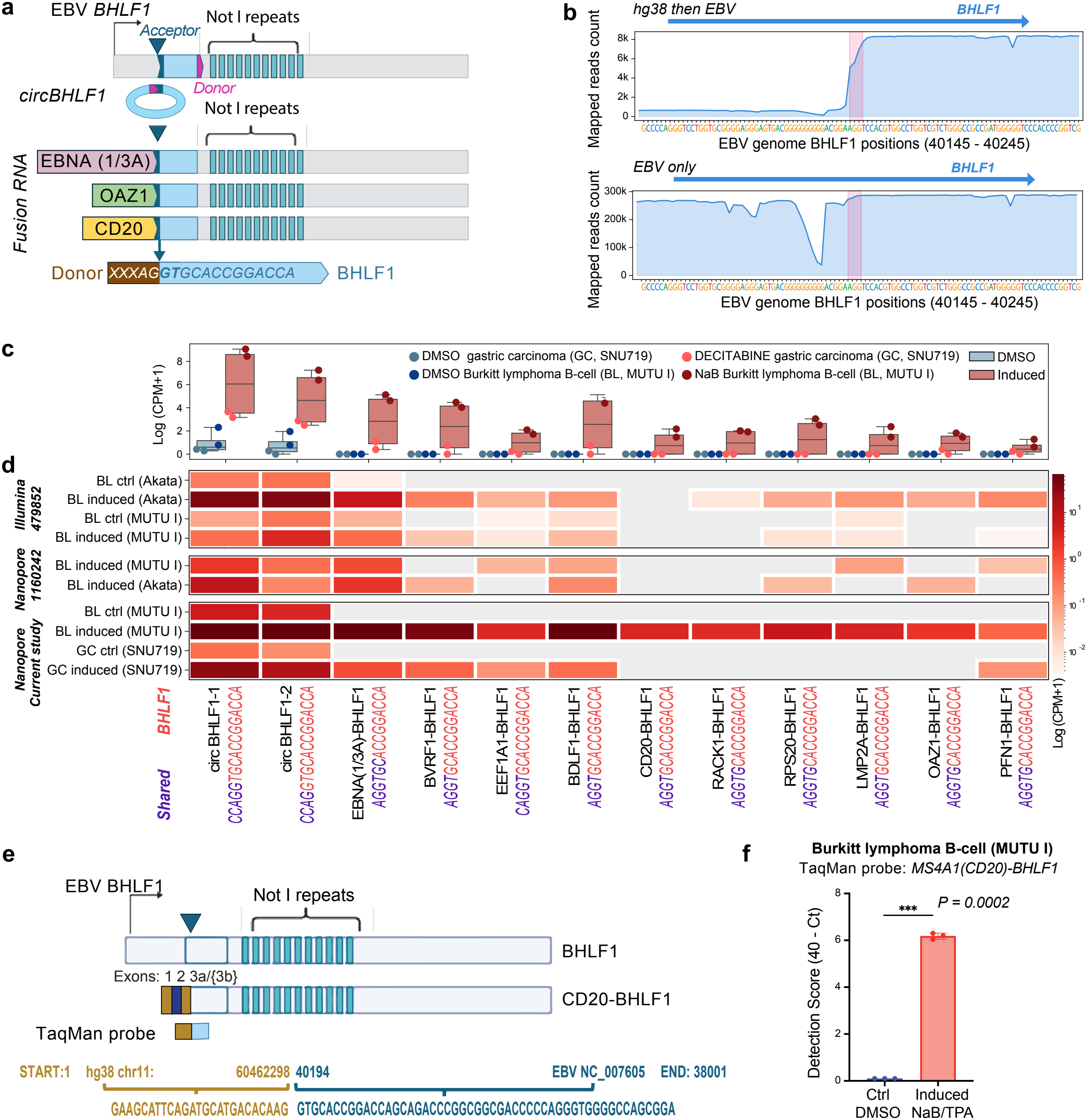
Diverse viral and cellular transcripts converge on a common *BHLF1* splice acceptor. **(a)** Schematic representation of *BHLF1* fusion transcripts. Transcripts initiated from external donors consistently splice to the circ*BHLF1* acceptor site and include the full BHLF1 region upstream of the NotI repeats. **(b)** Read coverage across the BHLF1 splice acceptor region (EBV genomic positions 40,145–40,245) for human–BHLF1 fusion transcripts containing sequences mapping to both the human (hg38) and EBV genomes (top) and transcripts mapping exclusively to EBV (bottom). The shaded region highlights the common splice acceptor. **(c)** abundance of circular and fusion transcripts quantified by exact matching to unique junction sequences and expressed as log-transformed counts per million (CPM + 1) in control and lytically induced SNU-719 gastric carcinoma and MUTU-I Burkitt lymphoma cells. Individual points represent biological replicates. **(d)** Reproducibility of BHLF1 splice junctions across the current study and two independent datasets comprising Nanopore long-read (PRJNA1160242^19^), and Illumina short-read (PRJNA479852^17^) RNA sequencing. Heatmap colors indicate mean normalized junction abundance across the indicated cell lines and conditions. Corresponding junction sequences are shown below. **(e)** Schematic of the MS4A1 (CD20)-BHLF1 fusion transcript showing the incorporation of MS4A1 5′-UTR exons, the junction-specific TaqMan probe, and the sequence spanning the human-viral junction. **(f)** Junction-specific TaqMan RT-qPCR validation of the MS4A1-BHLF1 fusion in MUTU-I cells following NaB/TPA-induced lytic reactivation compared with DMSO-treated controls. Detection scores are expressed as 40 - Ct (P = 0.0002).

In addition to contigs mapping to *BHLF1* and other EBV genes, we identified *BHLF1*-containing contig segments that could not be aligned to the EBV genome. BLAST analysis showed that these contigs and their supporting reads transitioned from regions mapping to human transcripts to regions mapping to *BHLF1*. Alignment of both contigs and reads to a combined human-EBV reference confirmed these observations. Individual ONT direct RNA sequencing reads spanning the human-BHLF1 fusion junctions provided evidence that these chimeric transcripts were not merely artifacts of transcript assembly. Remarkably, human-viral and viral-viral fusion transcripts converged on the same BHLF1 splice acceptor (**Fig. 2b**). We then quantified these events by compiling junctions representing the most abundant noncanonical *BHLF1* transcripts; two circBHLF1 isoforms (one previously reported^16^, and one novel), four EBV-*BHLF1* fusions, and six host-*BHLF1* transcripts (**Fig. 2c**). Notably, the same splice acceptor was previously identified in a *PLGRKT-BHLF1* chimeric transcript reconstructed from a primary EBV-positive gastric adenocarcinoma in TCGA and supported by multiple junction-spanning reads^29^.

To confirm these events and minimize potential artifacts, we leveraged two independent datasets, including one generated using a comparable long-read sequencing approach^19^, and another with short-read mRNA and circular RNA data in EBV latent and lytic conditions^17^. Most events were reproduced in these cohorts with identical splice junctions, often at high abundance, and largely recapitulated the induction patterns observed in the original dataset (**Fig. 2d**). Furthermore, application of the ONT artifact-detection method DeepChopper^30^ provided additional evidence against a sequencing artifact explanation (Fig. S2a,b).

Pathway analysis of host genes fused to the *BHLF1* transcript revealed strong enrichment for cytoplasmic translation and peptide biosynthetic process, reflecting many ribosomal protein and translational regulatory factors (e.g. *EEF1A1*)^31^. Additional enriched pathways include regulation of ubiquitin protein ligase activity, p53-mediated signal transduction, and apoptotic signaling^32^ (Fig. S2c). These findings suggest that *BHLF1* mediated trans-splicing involves genes implicated in cellular processes relevant to viral infection and disease.

Among these fusion transcripts, we identified a chimeric RNA joining the 5′ untranslated region of *MS4A1*, which encodes the B-cell surface protein CD20, to the common *BHLF1* splice acceptor. Junction-specific TaqMan RT-qPCR independently validated the formation of the *MS4A1-BHLF1* fusion and its increased detection following lytic reactivation in MUTU-I cells (P = 0.0002; **Fig. 2e,f**, Fig. S3a).

### BHLF1 reorganizes nuclear speckles, and fusion formation is sensitive to spliceosome inhibition

Previous studies have found that *BHLF1* RNA can colocalize with RNA splicing factors and nuclear condensates adjacent to viral replication compartments^33^. We performed RNA-FISH using probes to the GC-rich repeat region of *BHLF1* as well as the repeat region of *LF3* (Fig. S3b,c). Following lytic reactivation, both transcripts accumulated in large nuclear condensates containing SON, a key organizer of nuclear speckles and RNA-processing compartments^34^. This localization was observed in MUTU-I following NaB/TPA induction and in the EBV positive gastric cancer cell line SNU-719 following decitabine treatment. In both cell lines, SON-positive nuclear condensates were markedly enlarged following lytic reactivation (**Fig. 3 a,b**).

**Fig. 3.**
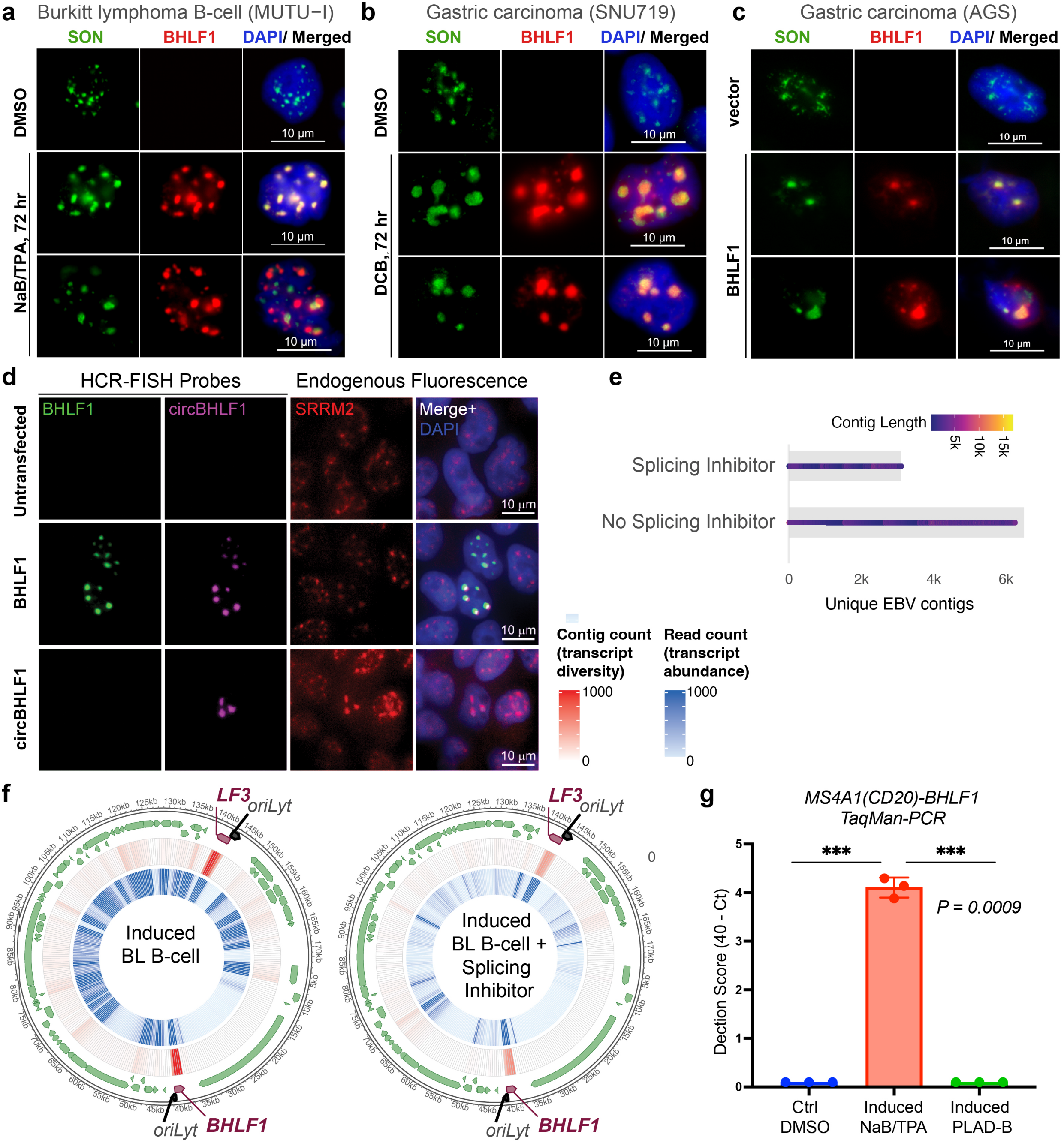
BHLF1 localizes to nuclear speckles and its trans-splicing depends on spliceosome activity. **(a-c)** RNA-FISH and immunofluorescence analysis of BHLF1 RNA (red) and the nuclear speckle marker SON (green) in MUTU-I cells following NaB/TPA-induced lytic reactivation (a), SNU-719 cells following decitabine-induced lytic reactivation (b), and EBV-negative AGS cells transfected with BHLF1 or empty vector (c). **(d)** HCR-FISH detection of BHLF1 (green) and circBHLF1 (magenta) in HeLa cells expressing full-length BHLF1 or circBHLF1, together with endogenously mScarlet-tagged SRRM2 (red), a nuclear speckle marker. Untransfected cells served as controls. Nuclei were stained with DAPI (blue). Scale bars, 10 μm. **(e)** Number of distinct EBV transcript contigs assembled from lytically induced MUTU-I cells in the presence or absence of the spliceosome inhibitor pladienolide B (PLAD-B). Colors indicate contig length. **(f)** Genome-wide distribution of EBV transcript diversity (red, distinct contigs) and abundance (blue, mapped reads) following lytic induction without (left) or with (right) PLAD-B treatment. **(g)** Junction-specific TaqMan RT-qPCR quantification of the MS4A1-BHLF1 fusion in MUTU-I cells under control conditions, following lytic induction with NaB/TPA, and following lytic induction in the presence of PLAD-B. Detection scores are expressed as 40 - Ct.

To determine whether *BHLF1* itself is sufficient to localize to SON-associated nuclear condensates and induce these changes, we ectopically expressed *BHLF1* in EBV-negative AGS cells. *BHLF1* RNA similarly co-localized with SON-positive nuclear condensates and induced their reorganization in the absence of other EBV genes (**Fig. 3c**). We further examined *BHLF1* localization using HCR-FISH in HeLa cells containing endogenously mScarlet-tagged SRRM2, a core nuclear speckle component. Both ectopically expressed BHLF1 and circBHLF1 RNAs localized to SRRM2-positive nuclear speckles (**Fig. 3d**), independently of other EBV factors.

To test whether spliceosome activity is required for fusion RNA formation, we treated lytically reactivated MUTU-I cells with pladienolide B (PLAD-B), a splicing inhibitor targeting SF3B1 which recognizes branch point adenosines during spliceosome assembly^35^. RT-PCR confirmed effective spliceosome inhibition, as evidenced by intron retention in RIOK3, a sensitive and validated marker of SF3B1 inhibition^36^ (Fig. S4a). Single-exon GAPDH amplification provided a splicing-independent normalization control (Table S1).

We then performed direct RNA ONT long-read sequencing of poly(A)-selected RNA from reactivated MUTU-I Burkitt lymphoma cells with and without PLAD-B treatment (NaB/TPA + PLAD-B vs NaB/TPA), collected 72 hours after reactivation. To exclude insufficient sequencing depth as an explanation for reduced fusion RNA detection, the PLAD-B-treated library was sequenced to greater depth (∼4.5 million reads) than the untreated library (∼1.5 million reads), with a mean read length of ∼1.5 kb in both libraries. Despite this increased sequencing depth, PLAD-B treatment reduced viral transcript diversity by approximately half (**Fig. 3e**), with marked reductions in transcript diversity at both the *BHLF1* and *LF3* loci (**Fig. 3f**). We further examined the effects of PLAD-B on human–viral fusion formation using a junction-specific TaqMan assay targeting the MS4A1–BHLF1 fusion transcript (**Table S2**). PLAD-B treatment reduced fusion transcript detection to levels comparable to those observed in non-reactivated cells (**Fig. 3g**, p=0.009). PLAD-B treatment also reduced the abundance of other human-BHLF1 fusion transcripts, as well as transcripts spanning both BHLF1 back-splice junctions (Fig. S4b-d). Together, these findings support the involvement of the host spliceosome in both *BHLF1* circularization and human-viral fusion RNA formation.

### BHLF1 is sufficient to drive trans-splicing through a defined splice acceptor

*BHLF1* is known to form circRNAs through back-splicing^16,17^. We confirmed the previously reported circBHLF1 and identified an additional circBHLF1 species that utilizes the same *BHLF1* splice acceptor site (**Fig. 4a**). Both circBHLF1 isoforms increased in activated cells (**Fig. 2c**), and their abundance was reduced by PLAD-B treatment, supporting their generation through spliceosome-mediated back-splicing (Fig. S4b,c).

**Fig. 4.**
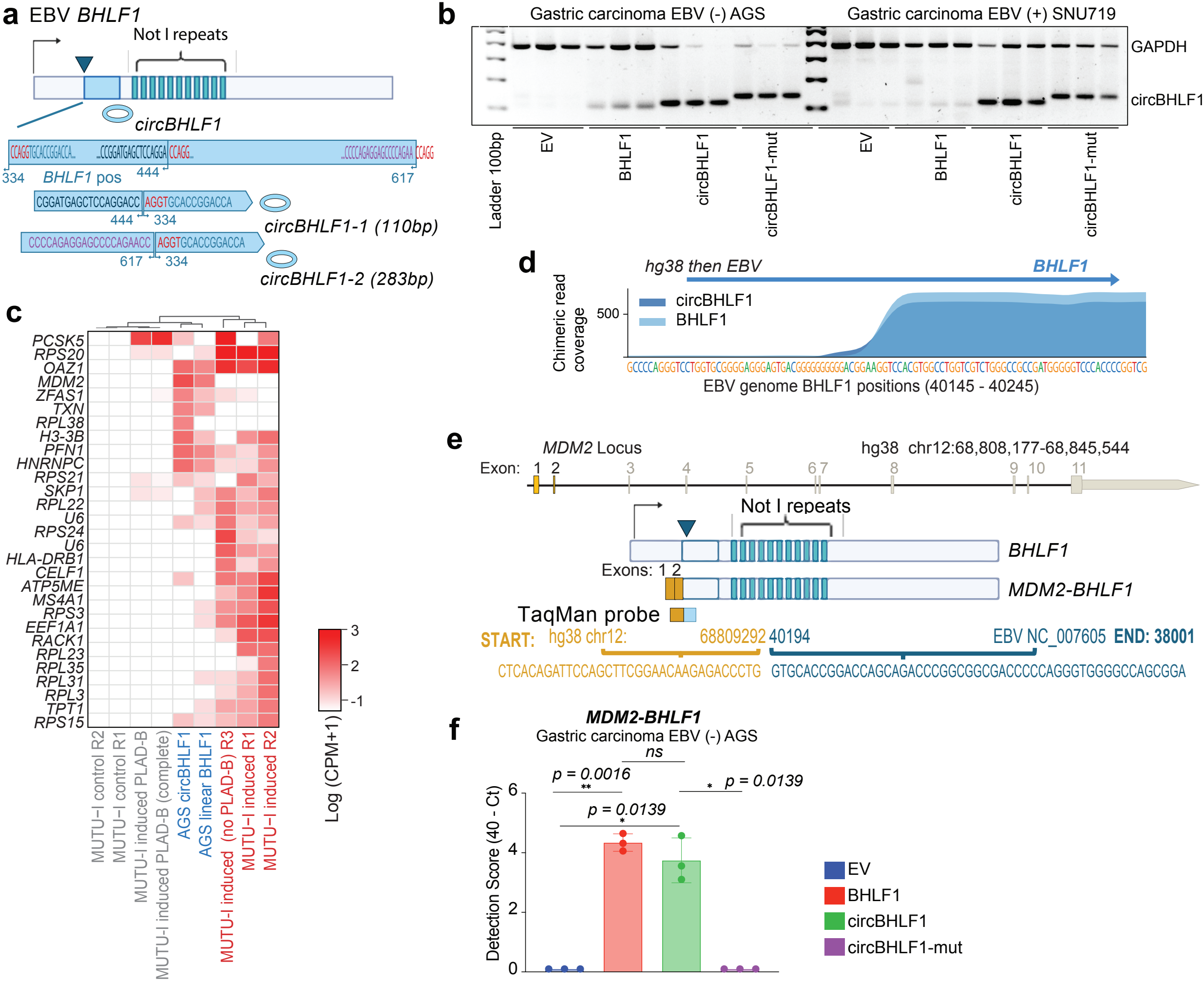
BHLF1 is sufficient to drive trans-splicing through a defined splice acceptor. **(a)** Schematic of the BHLF1 locus and two circBHLF1 isoforms generated through back-splicing of distinct donor sites to a common splice acceptor upstream of the NotI repeats. Corresponding junction sequences and isoform sizes are indicated. **(b)** Multiplex RT-PCR analysis of circular BHLF1 transcripts in EBV-negative AGS and EBV-positive SNU-719 gastric carcinoma cells transfected with empty vector (EV), full-length BHLF1, circBHLF1, or the splice acceptor mutant circBHLF1-mut. Circular transcripts were detected using divergent primers spanning the back-splice junction. GAPDH served as an internal control. **(c)** Heatmap showing the normalized abundance of human–BHLF1 fusion transcripts in MUTU-I cells under control conditions and following lytic induction with or without PLAD-B treatment, alongside EBV-negative AGS cells expressing full-length BHLF1 or circBHLF1. Colors indicate log-transformed counts per million (CPM + 1). (d) Nucleotide-level coverage of human-*BHLF1* chimeric reads in EBV-negative AGS cells expressing full-length *BHLF1* (light blue) or circBHLF1 (dark blue) across a 100-nt region surrounding the common BHLF1 splice acceptor. Coverage profiles are Gaussian-smoothed and displayed in the direction of *BHLF1* transcription. **(e)** Schematic of the *MDM2–BHLF1* fusion transcript showing the first two exons of *MDM2* joined to the common *BHLF1* splice acceptor, the junction-specific TaqMan probe, and the sequence spanning the human–viral junction. **(f)** Junction-specific TaqMan RT-qPCR quantification of *MDM2-BHLF1* fusion transcripts in EBV-negative AGS cells expressing the indicated constructs. Fusion transcripts were detected following expression of full-length BHLF1 and circBHLF1 but were undetectable in cells expressing the splice acceptor mutant or empty vector. Detection scores are expressed as 40 − Ct.

To determine whether *BHLF1* alone is sufficient to generate human-viral fusion transcripts, we expressed full-length *BHLF1* or circBHLF1 in EBV-negative AGS gastric carcinoma cells, validating both constructs by multiplex RT-PCR (**Fig. 4b**, Table S1). ONT direct RNA sequencing revealed that both transcripts independently generated human-*BHLF1* fusions utilizing the same *BHLF1* splice acceptor site (**Fig. 4c-d**).

Among the prominent fusion partners identified in AGS cells was *MDM2*, with a donor splice site at the end of exon 2, a region implicated in complex RNA processing, including circRNA formation^37–39^. Junction-specific TaqMan RT-qPCR validated the formation of *MDM2-BHLF1* fusion transcripts following expression of either full-length BHLF1 or circBHLF1 (**Fig. 4e-f**). Mutation of the *BHLF1* splice acceptor abolished detectable *MDM2–BHLF1* fusion formation (**Fig. 4f**), demonstrating its dependence on the integrity of the acceptor site. Consistent with these observations, splice-site prediction using Human Splicing Finder^40^ identified the *BHLF1* junction as a strong candidate splice acceptor (MaxEnt score, 11.25; Fig. S4f). Together, these findings establish that BHLF1 alone is sufficient to engage the host splicing machinery, acting as a viral RNA hub that recruits diverse cellular transcripts into chimeric RNAs independently of EBV infection.

### Cell-type-specific BHLF1 trans-splicing is associated with altered host protein expression

To investigate the determinants of *BHLF1* fusion partner selection, we compared fusion partners detected across MUTU-I, SNU-719, and AGS cells. Among genes with sufficient transcript coverage across all three cellular models, 150 of 171 (88%) fusion partners were detected in only one model, whereas only four were shared across all three (**Fig. 5a**). This limited overlap highlights the strong cellular-context dependence of *BHLF1*-mediated trans-splicing.

**Fig. 5.**
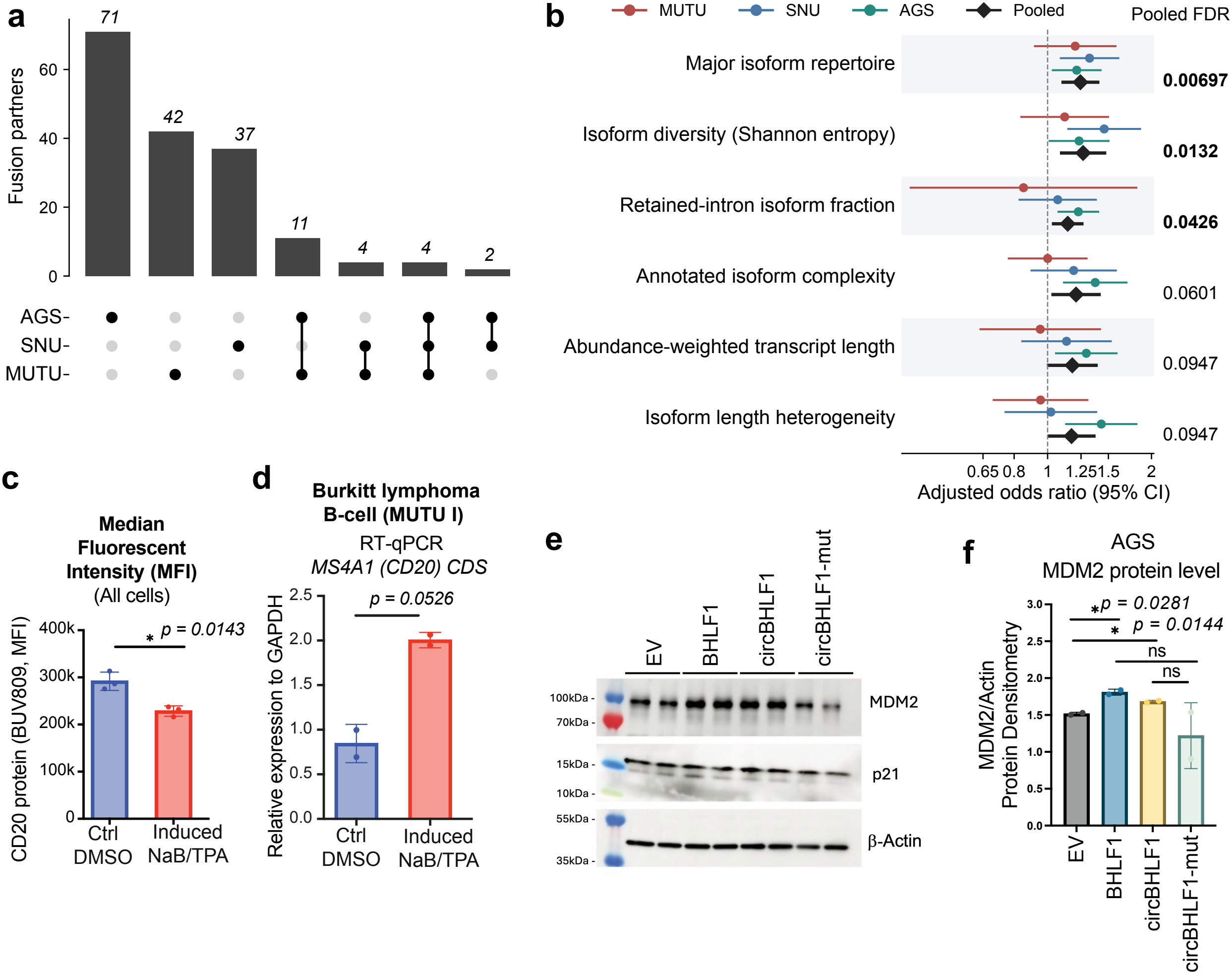
Cell-context-dependent *BHLF1* fusion partner selection and modulation of host protein abundance. **(a)** UpSet plot showing shared and cell-specific fusion partners across MUTU-I, SNU-719, and AGS cells. **(b)** Associations between transcript isoform characteristics and fusion partner selection after adjustment for gene expression. Adjusted odds ratios and 95% confidence intervals are shown for individual cell lines and the pooled analysis, with corresponding pooled FDR-adjusted P values. **(c)** Cell-surface CD20 protein abundance measured by flow cytometry in control and NaB/TPA-induced MUTU-I cells. MFI, median fluorescence intensity. P-value was calculated using Welch’s t-test. **(d)** RT-qPCR quantification of MS4A1 transcripts using assays targeting the 5′ UTR or the exon 3b-4 coding region in control and NaB/TPA-induced MUTU-I cells. Data are mean ± SEM. P-value was calculated using unpaired, two-tailed Welch’s t-test. **(e)-(f)** Western blotting and densitometric quantification analysis revealed increased MDM2 protein expression in AGS cells transfected with *BHLF1* or circBHLF1, whereas mutation of the *BHLF1* splice acceptor site in circBHLF1-mut attenuated this effect on protein expression.

We next investigated which host transcript characteristics were associated with *BHLF1* fusion partner selection after accounting for transcript abundance. After adjusting for gene expression, fusion partners were associated with a broader repertoire of major isoforms (FDR = 0.007), greater isoform diversity (FDR = 0.013), and a higher fraction of retained-intron isoforms (FDR = 0.043; Fig. 5b). Additional associations were observed for annotated isoform complexity, transcript length, and isoform length heterogeneity at FDR below 0.1. These results suggest that fusion partner selection depends not only on transcript abundance but also on the complexity of host RNA processing.

Notably, prominent cellular-context-specific fusion partners included genes relevant to the biology of their respective cells, including *MS4A1* (CD20) in MUTU-I Burkitt lymphoma cells and *MDM2* in AGS gastric carcinoma cells. CD20 is a B-cell-specific surface glycoprotein^41,42^ whose expression is post-transcriptionally regulated through alternative 5′-UTR splicing. To determine whether formation of the *MS4A1-BHLF1* fusion coincided with changes in CD20 protein abundance, we quantified cell-surface CD20 by flow cytometry before and after EBV reactivation. Lytic induction resulted in a significant reduction in surface CD20 (P = 0.0143; **Fig. 5c**), despite a trend toward increased MS4A1 transcript abundance measured within the coding sequence (P = 0.0526; **Fig. 5d**). This discordance is consistent with post-transcriptional regulation of CD20 during EBV reactivation and raises the possibility that fusion with BHLF1 contributes to this process^42^.

In EBV-negative AGS cells, expression of full-length *BHLF1* or circBHLF1 significantly increased MDM2 protein abundance relative to empty-vector controls (P = 0.0281 and P = 0.0144, respectively), whereas no significant increase was observed following expression of the splice acceptor mutant (**Fig. 5e,f**). Together, these observations suggest that BHLF1-mediated trans-splicing targets distinct, biologically relevant genes across cellular contexts, potentially modulating different cellular functions and cancer-associated pathways.

## DISCUSSION

Using long-read direct RNA sequencing and de novo transcript reconstruction, we identified a previously unrecognized mechanism of transcript diversification in EBV-infected cells. Whereas previous studies have characterized the extensive complexity of the EBV transcriptome^17,19,24,25^ and its ability to diversify host transcription through noncanonical initiation sites^43^, our findings reveal that a single viral RNA can exploit the host splicing machinery to generate diverse viral-viral and host-viral chimeric transcripts. *BHLF1*-mediated trans-splicing occurs through a common splice acceptor, depends on spliceosome activity, and can be recapitulated in the absence of EBV infection. The previous identification of a *BHLF1* fusion transcript in primary EBV-positive gastric adenocarcinoma^29^ and the detection of circBHLF1 in oral hairy leukoplakia by back-splice junction-specific RNA in situ hybridization (Fig. S5a) support the relevance of noncanonical BHLF1 splicing in human EBV-associated diseases.

*BHLF1* is a highly abundant lytic EBV transcript^44^ with established roles in lytic DNA replication through RNA-DNA hybrid formation at oriLyt^45^ as well as latency maintenance and B-cell immortalization^44^. Our findings uncover an additional role for *BHLF1* as a viral RNA hub for trans-splicing. The pronounced cellular-context dependence of fusion partner selection and its association with transcript isoform diversity and intron retention suggest that trans-splicing is influenced by the processing state of cellular RNAs and their accessibility to the host splicing machinery. Incompletely spliced and intron-retaining transcripts can exhibit prolonged residence in nuclear speckles^46^, where BHLF1 also accumulates. This spatial convergence may facilitate trans-splicing, allowing a single abundant viral RNA to engage diverse cellular transcripts. The shared *BHLF1* splice acceptor suggests that back-splicing and trans-splicing may represent alternative or competing RNA processing pathways. The extensive circularization of transcripts from the KSHV PAN/K7.3 locus during lytic reactivation^16^ suggests that highly transcribed gammaherpesvirus loci may be particularly conducive to noncanonical splicing, although whether this extends to viral-host trans-splicing remains unknown.

The cellular specificity of *BHLF1* fusion partners raises the possibility that trans-splicing modulates distinct biological processes across infected cell types. In Burkitt lymphoma cells, *MS4A1-BHLF1* fusion formation coincided with reduced surface CD20 abundance, whereas in gastric carcinoma cells, *BHLF1* expression was associated with increased MDM2 protein levels. Both *MS4A1* and *MDM2* are subject to translational regulation through alternative 5′-UTRs, with alternative splicing of the *MS4A1* 5′-UTR implicated in resistance to CD20-directed immunotherapies^42^. Viral trans-splicing may therefore influence the expression of disease-relevant proteins by altering the processing or relative abundance of translationally distinct host transcripts. However, establishing a direct causal relationship between individual fusion transcripts and changes in protein expression will require further investigation.

Beyond the modulation of endogenous protein expression, *BHLF1*-mediated trans-splicing may expand cellular and viral coding potential. Several fusion transcripts retain donor-derived reading frames containing previously identified HLA-I-presented peptides^47^ fused in-frame to conserved *BHLF1*-derived C-terminal motifs (Fig. S5b-e). Reanalysis of published proteomic data^48^ also identified previously unreported *BHLF1*-derived peptides corresponding to two distinct reading frames (Fig. S6). Whether these peptides originate from fusion transcripts and influence cellular functions or antigen presentation warrants further investigation.

Together, our findings identify *BHLF1* as a viral RNA hub capable of harnessing the host spliceosome to diversify viral and cellular transcriptomes. This mechanism expands our understanding of how viruses exploit host RNA processing and reveals a potential means by which a single viral RNA can reshape gene expression and protein output in a cellular-context-dependent manner.

## MATERIALS AND METHODS

### Cell culture and lytic reactivation

SNU-719 cells (EBV-positive gastric carcinoma) were cultured in RPMI-1640 (Gibco) supplemented with 10% fetal bovine serum (FBS), 1% penicillin-streptomycin, 1% GlutaMAX, and 1% L-glutamine. Lytic reactivation was induced by treatment with 7.5 μM decitabine (Sigma-Aldrich, A3656) for 48 h. MUTU-I cells (EBV-positive Burkitt lymphoma) were maintained in RPMI-1640 supplemented with 10% FBS, 1% penicillin-streptomycin, 1% GlutaMAX, and 1% L-glutamine; lytic reactivation was induced with 2 mM sodium butyrate and 20 ng/mL 12-O-tetradecanoylphorbol-13-acetate (TPA; Sigma-Aldrich) for 72 h. EBV-negative AGS gastric cancer cells were maintained in RPMI-1640 supplemented with 10% FBS, 1% penicillin-streptomycin, 1% GlutaMAX, and 1% L-glutamine. All cell lines were maintained at 37°C in a humidified atmosphere with 5% CO₂.

### Long-read direct RNA sequencing

Library preparation and sequencing. Total RNA was extracted using the RNeasy Mini Kit (Qiagen) following the manufacturer’s instructions. Direct RNA sequencing libraries were prepared using the Oxford Nanopore Technologies Direct RNA sequencing Kit (SQK-RNA004) and sequenced on a PromethION flow cell.

Basecalling was performed with Dorado (v0.7.2) using the high-accuracy supervised model rna004_130bps_sup@v5.0.0, starting from POD5 raw signal files.

### De novo assembly of unique EBV transcripts

The output FASTQ files were aligned to the EBV reference genome (NC_007605.1) using minimap2 ^49^ v2.30-r1287 with the parameters minimap2 -ax map-ont --sam-hit-only -B 4, while all other options were kept at default settings. The resulting SAM files were converted back to FASTQ format using samtools FASTQ v1.22.

RNA-Bloom2 v2.0.1 ^26^ was then run on the EBV-aligned FASTQ files using the command rnabloom assemble -long FASTQ_FILE -stranded -t16, with all other parameters set to default. The assembled transcripts were clustered using CD-HIT^50^ v4.8.1 with the command cd-hit-est -c 0.95 -n 5, while all remaining parameters were kept at default settings.

To evaluate clustering parameters for the detection and definition of unique contigs used as an estimator of transcript diversity, we performed a parameter search across sequence identity thresholds ranging from 0.95 to 0.5 (Fig. S1a). A clustering identity threshold of 0.95 was selected for all downstream analyses. For each sample, the resulting FASTA files containing cluster representative sequences were used for downstream analyses.

### Annotations of de novo assembled EBV transcripts

RNA-Bloom2 contigs were aligned to the EBV genome using minimap2 with the command minimap2 -ax splice -uf -N 2 -B 4, while all other parameters were kept at default settings.

Potential fusion contigs were identified using a two-step approach. First, each base-pair position in the EBV genome was annotated using the NCBI GTF annotation file for genome assembly ASM240226v1. Second, minimap2 CIGAR string alignments were parsed to determine the per-base genomic alignment positions of each contig and generate positional contig coverage across the EBV genome. Contigs containing alignments to multiple annotated EBV genomic regions were investigated as EBV-EBV fusions. Contigs containing soft- or hard-clipped regions greater than 500 bp were classified as candidate EBV-human fusion transcripts.

To identify the non-EBV component of these contigs, candidate fusions were aligned to the human transcriptome (GENCODE v49 all transcripts) using minimap2 with the command minimap2 -ax splice -uf -N 2 -B 4, with all other options set to default. Contigs were classified as EBV-human fusions if distinct portions of their sequences aligned uniquely to the EBV genome and the human transcriptome, respectively. *BHLF1* and *LF3* showed the highest numbers of EBV-human fusion contigs.

To quantify the frequency of reads supporting these fusion transcripts, *BHLF1* and *LF3* fusion contigs were extracted, indexed with minimap2, and the original nanopore reads were realigned using minimap2 -x map-ont -c --sam-hit-only -B 4, with all other parameters kept at default settings. To exclude partially aligned human reads, PAF alignments were filtered to retain only reads covering >98% of the contig length at >90% sequence identity, ensuring that only full-length supporting reads were counted.

To quantify read coverage across the EBV genome, original Dorado FASTQ reads were aligned to the EBV genome using minimap2 with the command minimap2 -ax map-ont --sam-hit-only -B 4, while all other parameters were kept at default settings. The CIGAR strings from primary alignments were parsed to calculate per-position read coverage across the EBV genome. Reads aligning to the EBV genome were subsequently realigned to the human transcriptome using the minimap2 command minimap2 -ax splice -uf -k14. Reads that aligned to both the EBV genome and the human transcriptome were classified as candidate EBV-human fusion reads, and their positional coverage across the EBV genome was calculated as described above.

### Quantification of reads mapping to BHLF1 fusion and circular transcripts from long-read RNAseq

We used two complementary approaches to obtain more reliable results.

1. <u>Precise matching to unique junction sequences</u>. We quantified fusion junction reads using a predefined set of junction sequences that uniquely mapped to a human gene on the left side of the junction and *BHLF1* on the right side (Table S3). To quantify reads containing these precise junctions, we developed a custom Python script that performed exact-match extraction directly from the original FASTQ files, including reverse-complement sequences. This stringent approach minimizes false-positive detection but likely underestimates fusion read abundance, excluding reads containing sequencing errors within the junction sequences. This exact-match quantification approach was applied across all cell models in this study, and an external long-read dataset with accession PRJNA1160242^19^ as well as a short-read dataset with accession PRJNA479852^17^, obtained with SRA toolkit and subjected to identical processing.
2. <u>Quantification using secondary alignments</u>. As an orthogonal approach, the original FASTQ reads were aligned to a joint EBV genome-human transcriptome reference using minimap2 with the command minimap2 -ax map-ont -N 2 -B 4, while all other parameters were kept at default settings. Supplementary alignments were excluded using samtools view -h -F 2048. Reads aligning to human transcripts were identified directly from the SAM output. Reads aligning to the EBV genome were annotated by converting SAM files to BED format using samtools and bedtools, followed by intersection with an EBV BED annotation file generated from the EBV GTF annotation used above. Fusion reads were defined as reads containing distinct regions aligning to the EBV genome and the human transcriptome, respectively.

### DeepChopper filtering of technical chimeras

To determine whether the observed EBV-human fusions could arise from nanopore sequencing artifacts, we used DeepChopper^30^ to identify technical chimeras within our datasets. DeepChopper v1.3.3 was installed in a Python 3.10 environment with PyTorch v2.6.0+cu124 and run on an NVIDIA A40 GPU using the command deepchopper predict FASTQ --gpus 1 --model rna004. Predicted fusion reads were subsequently processed using deepchopper chop PREDICTIONS FASTQ --output-chopped. Reads split during the deepchopper chop step were classified as technical chimeras and cross-referenced against the identified EBV-human fusion reads (Fig. S2a,b).

### Pathway enrichment analysis

Human genes identified through both EBV-human fusion contig analysis and secondary alignments to the human transcriptome and EBV genome were used for pathway enrichment analysis. Pathway enrichment was obtained from pathways in STRING^51^ with pathways considered significant at a false discovery rate (FDR)-adjusted P value < 0.05. Only genes supported by at least five reads were included in pathway analyses. FDR-adjusted p-values and associated pathways and genes were visualized in Python.

### Gene-Level Quantification and Differential Expression Analysis

To validate induction of the viral lytic transcriptional program, basecalled ONT direct RNA sequencing reads were aligned to a composite reference genome comprising the telomere-to-telomere human genome assembly T2T-CHM13v2.0 (GCF_009914755.1) and the corresponding EBV genome assemblies, ASM2793499v1 (GCA_027934995.1) for SNU-719 cells and ASM2793380v1 (GCA_027933805.1) for MUTU-I cells, using minimap2 in splice-aware mode (-ax splice -uf -k14). Gene-level read counts were obtained using featureCounts (Subread package) in long-read mode (-L), assigning reads to genes based on exon annotations and gene_id attributes. Count matrices were used exclusively for gene-level expression analysis, independently of transcript reconstruction, transcript diversity estimation, splice-junction discovery, circular RNA identification, or fusion transcript detection, which were performed using independent long-read analyses described elsewhere in this study. Gene-level read counts were converted to counts per million mapped reads (CPM) for visualization. Differential expression analysis was performed separately for SNU-719 and MUTU-I cells using DESeq2^52^, comparing latent and lytically induced conditions (two biological replicates per condition). Genes with an adjusted p-value < 0.05 and an absolute log2 fold change > 1 were considered significantly differentially expressed. These results were used to generate Figs. S1b and S1c, illustrating induction of viral lytic genes following reactivation.

### Plasmids, transfection, and sequence verification

Full-length *BHLF1* was cloned into pcDNA3.0(+) (Invitrogen) under CMV promoter control. For ectopic circBHLF1 expression, we used a modified pcDNA3.1(+) Laccase2 MCS Exon Vector (Addgene plasmid #69893; a gift from Jeremy Wilusz), in which the sequence to be circularized is flanked by Drosophila laccase2 intron fragments that promote back-splicing. Because the parental vector generated unintended back-splicing products from cryptic splice donor sites within the laccase2 introns, two nucleotides in the vector backbone were mutated to disrupt these sites, generating pcDNA3.Laccase2 (AA mut; plasmid #4444, Extended Data 1). The BHLF1 sequence spanning its endogenous back-splice acceptor and donor sites was cloned into this backbone to generate pcDNA3.Laccase2.circBHLF1 (plasmid #4445, Extended Data 2). The Laccase2-circBHLF1 plasmid was generously provided by the laboratory of Yuan Chang at the University of Pittsburgh. The cloned sequence was derived from EBV strain B95-8 and differs by one nucleotide from the corresponding MUTU-I and Akata sequences. Circularization was validated by RT-PCR using divergent primers. For splice-acceptor mutagenesis, a separate 10-nucleotide substitution was introduced into the BHLF1 splice-acceptor region of pcDNA3.Laccase2.circBHLF1 using the Q5 Site-Directed Mutagenesis Kit (New England Biolabs), generating circBHLF1^mut. This mutation is distinct from the two nucleotide substitutions in the laccase2 vector backbone described above. Primer sequences are provided in Table S1. All constructs were verified by full-plasmid Nanopore sequencing (Plasmidsaurus). Transfections were performed using Lipofectamine 2000 (Thermo Fisher Scientific) with 5 μg of plasmid DNA per condition according to the manufacturer’s instructions. Cells were harvested 48 h post-transfection.

### circRNA validation

Total RNA was reverse-transcribed using SuperScript IV Reverse Transcriptase (Thermo Fisher Scientific) and random decamers. circBHLF1 back-splice junctions were amplified by multiplex RT-PCR using divergent primers together with GAPDH primers as an internal amplification control; primer sequences are provided in Supplementary Table S1. PCR products were resolved on 1.8% agarose gels and visualized by ethidium bromide staining.

### TaqMan RT-qPCR

Custom TaqMan assays were designed to target BHLF1–host fusion junction sequences identified de novo from long-read sequencing data. Each assay comprised a pair of junction-spanning primers and an internal 6-FAM / ZEN /IBFQ-labeled hydrolysis probe. Complete assay sequences are listed in Supplementary Table S2. qPCR reactions were performed using TaqMan™ Universal PCR Master Mix (Thermo Fisher Scientific, 4304437) on a QuantStudio 7 Flex Real-Time PCR System. Undetermined Ct values were assigned a threshold of 40.

### Spliceosome inhibition

Pladienolide-B (Sigma-Aldrich, SML2979) was dissolved in DMSO and added to culture medium at a final concentration of 50 nM for 72 h prior to RNA extraction, following conditions adapted from Kashyap et al^36^. DMSO at an equivalent volume served as vehicle control. Effective SF3B1 inhibition was confirmed by RT-PCR detecting intron retention within RIOK3^36^ using GAPDH, amplified with primers positioned within a single exon, as a normalization control not influenced by splicing inhibition. RT-PCR primer sequences are provided in Supplementary Table S1.

### RNA-FISH (RNA fluorescence in situ hybridization assay)

Briefly, the transfected or induced cells, plated on coverslips, were incubated for 7 min in ice-cold CSK buffer (10 mM NaCl, 300 mM sucrose, 3 mM MgCl2, 10mM PIPES pH 7.0) with 0.5% Triton X-100, and 1 mM Vanadyl (BioLabs, S1402S). The cells were then rinsed in 1x PBS and fixed for 10 min in paraformaldehyde (4%) in 1x PBS. Cells were then dehydrated through an ethanol series: 70%, 80%, 95%, 100%, 2 minutes each wash, and then air-dried for 5 minutes. For hybridization: RNA-probe (BHLF1 Dye-800) was denatured in hybridization mix solution (2x SSC-buffer, 2 mg/mL BSA, 10% dextran sulfate, 50% ultrapure formamide) at 74°C for 10 minutes followed by annealing for 30 min at 37°C in the presence of RNase inhibitor. The denatured RNA probe was added to the coverslips with cells and incubated overnight, at 37°C. After hybridization the coverslips with cells were washed with 2x SSC-buffer, 50% formamide at 39°C, three times (5 min each), then washed in 1x SSC-buffer for 10 min, and in 4x SSC-buffer at room temperature. After the last washing the cells were incubated with primary antibodies (rabbit anti-SON/DBP5, 1:200, Abcam, AB121759) in blocking solution for 1 hour at room temperature, followed by secondary AlexaFluor488 anti-rabbit antibodies (1:1,000, Invitrogen, A11008,) for 1 hour at room temperature. Nuclei were counterstained with 0.1 µg/mL DAPI (SIGMA) and coverslips were mounted with Prolong Gold Antifade Mounting solution (Life Technologies, # P36930). For Hybridization Chain Reaction-amplified FISH (HCR-FISH) pairs of 20-mer DNA oligos targeting the BHLF1 circRNA exon or downstream exon were designed using Stellaris probe designer (LGC Biosearch), appended to B1 or B4 amplifier sequences, and purchased from IDT. B1-Alexa647 and B4-Alexa488 amplifier hairpins were ordered from Molecular Instruments. HCR-FISH was performed on HeLa cells containing endogenous SRRM2 loci tagged with fluorescent mScarlet^53^ following the standard protocol for HCR-FISH v3.0^54^. All images were acquired with a Thermo Evos M5000 or a Nikon 80i Upright Microscope (Nikon Instruments) using Nikon NIS Elements, AR Advanced Research software, version 6.10.01 (Nikon).

### Western blot

Cells were lysed in RIPA buffer supplemented with a protease inhibitor cocktail (Sigma-Aldrich). Equal amounts of protein (15 μg per lane) were separated by 10% SDS-PAGE and transferred onto nitrocellulose membranes. Membranes were blocked with 5% non-fat dry milk in TBST and incubated overnight at 4°C with the following primary antibodies: anti-MDM2 (rabbit monoclonal, Thermo Fisher Scientific, Cat# 700555; 1:1000) or anti-MDM2 (mouse monoclonal, Thermo Fisher Scientific, Cat# 33-7100; 1:1000), anti-p21 (Cell Signaling Technology, Cat# 2947S; 1:1000), rabbit polyclonal anti-EBNA1 (Pocono Rabbit Farm; 1:1000), and HRP-conjugated anti-β-actin (Sigma-Aldrich, Cat# A3854; 1:50000). Following washes with TBST, membranes were incubated with the appropriate HRP-conjugated secondary antibodies for 1 h at room temperature. Immunoreactive proteins were detected using enhanced chemiluminescence (ECL) and visualized using an Amersham ImageQuant 800 imaging system. Band intensities were quantified using ImageJ software and normalized to β-actin.

### Flow cytometry

Cells were harvested and washed once in phosphate-buffered saline (PBS), then resuspended at 2.5 × 10^6^ cells/mL in PBS. Live/dead discrimination was performed using the LIVE/DEAD Fixable Aqua Dead Cell Stain Kit (Thermo Fisher Scientific, L34957; 1.5 μL per 100 μL cell suspension) for 20 min at room temperature in the dark. Cells were washed once in FACS buffer (PBS supplemented with 5% FBS, 1 mM EDTA, and 0.1% sodium azide) and stained with a BUV805-conjugated anti-CD20 antibody (BD Biosciences) (2 μL per 100 μL) for 30 min at room temperature in the dark. Cells were washed three times in FACS buffer by centrifugation at 400 × g for 5 min and resuspended in 400 μL FACS buffer for acquisition. Compensation controls were prepared using unstained beads, ARC reactive beads for the Aqua Live/Dead channel, and single-color bead controls for each fluorochrome. Data were acquired on a BD LSRFortessa flow cytometer and analyzed using FlowJo v10. Analysis was restricted to singlet live cells, and CD20 expression was quantified as median fluorescence intensity (MFI). At least 10,000 events were collected for each sample.

### BaseScope RNA in situ hybridization

circBHLF1 was detected using a custom BaseScope probe specific for the circBHLF1 back-splice junction (Advanced Cell Diagnostics, Bio-Techne). Akata cells, untreated or treated with anti-human IgG for 24 h to induce lytic reactivation, were prepared as formalin-fixed, paraffin-embedded cell pellets. Formalin-fixed, paraffin-embedded oral hairy leukoplakia tissue (EBV-OHL) was sectioned at 4 μm. BaseScope assays were performed using the BaseScope Detection Reagent Kit v2-RED according to the manufacturer’s protocol, with PPIB and DapB probes serving as positive and negative controls, respectively. An EBER-specific probe was used to assess EBV RNA expression in adjacent tissue sections. Sections were counterstained with hematoxylin and imaged at 20× and 40× magnification.

### Analysis of fusion partner selection and transcript characteristics

Analyses were restricted to protein-coding genes supported by more than ten reads per cellular model. Fusion partners were defined as genes with fusion read counts exceeding the 97.5th percentile within each model, and overlap was evaluated among genes meeting coverage requirements across all three models.

Transcript characteristics were derived from annotated isoform counts and included gene expression (log1p mean CPM), major isoform repertoire (90% cumulative abundance), Shannon entropy of the relative abundance distribution of isoforms within each gene, retained-intron and nonsense-mediated decay isoform fractions, annotated isoform count, abundance-weighted transcript length, isoform length heterogeneity, GC content, CpG frequency, and CpG observed-to-expected ratio (Extended Data 3).

Associations with fusion partner selection were evaluated using logistic regression with within-model standardized features and adjustment for gene expression using cubic splines (three degrees of freedom). Pooled models included cell-specific expression spline terms and gene-clustered robust standard errors. Odds ratios and 95% confidence intervals were calculated, with pooled FDR corrected P-values. Associations with FDR below 0.1 were visualized (Extended Data 3).

### Frame prediction and peptide enrichment analysis

*BHLF1*-containing reads were translated in all six reading frames to identify candidate ORFs. For human-*BHLF1* fusion transcripts, downstream analyses focused on ORFs initiated at the canonical translation start site of the corresponding human gene, with the reading frame extended through the fusion junction to the first in-frame stop codon. Predicted protein sequences were aligned against human UniProt protein sequences using DIAMOND^55^ to map *BHLF1*-containing reading frames to their corresponding human proteins and determine the human-derived regions retained within each predicted fusion product. HLA-I-presented peptides previously identified from the corresponding human proteins^47^ were then mapped to these regions. Enrichment of HLA-I peptides within these regions was assessed using a one-sided binomial test, with the expected probability calculated from the fraction of possible peptide positions within the full-length human protein encompassed by the retained human coding region. P values were FDR-corrected for multiple testing. Finally, predicted *BHLF1*-containing protein sequences were used as references to search proteomic datasets from lytically reactivated EBV-positive cells, and the number of predicted reading frames associated with each human protein that contained proteomics detected *BHLF1*-derived peptides was quantified to assess proteomic support for the predicted translation products.

### Proteomic analysis of predicted BHLF1 translation products

Ninety LC-MS/MS raw files from the whole-cell extract experiment reported by De La Cruz-Herrera et al.^48^ were downloaded from the ProteomeXchange dataset PXD034631. Raw data were reanalyzed using MSFragger v4.4.1 within the FragPipe v24 interface^56^. MS data were searched against the GenBank EBV M81 database (KF373730.1, downloaded 2-10-2026) and the SwissProt human database (UP000005640, downloaded 4-25-2025), supplemented with a custom database containing the predicted noncanonical proteins and common contaminants. Searches were performed using the standard LFQ-MBR workflow with modified mass tolerances of ±5 ppm for precursor ions and 10 ppm for fragment ions. Intensity normalization was disabled during label-free quantification. Selected spectra were exported and reannotated using Interactive Peptide Spectral Annotator^57^.

### Splice donor abundance and fusion sequence analysis

To assess the relationship between donor transcript abundance and *BHLF1* fusion junction detection, donor sequences were quantified using the same approach employed for fusion junction quantification, but counting reads matching the 25 nucleotides immediately upstream of each *BHLF1* fusion junction, without including the *BHLF1*-derived sequence. Donor abundance and corresponding fusion junction detection were compared across cell lines and experimental conditions. Nucleotide sequences surrounding the identified fusion junctions were aligned using MAFFT to derive an mRNA consensus sequence. Separately, predicted amino acid sequences of the corresponding fusion open reading frames (ORFs) were aligned using MAFFT to derive a protein consensus and identify conserved regions. MHC-I-presented peptides ^47^ were mapped to predicted fusion protein sequences to assess their overlap with donor-derived and *BHLF1*-derived regions. For MDM2 and LMP2A, additional peptides were obtained from the Immune Epitope Database (IEDB), using data from MHC-I immunopeptidomics experiments performed in EBV-positive cells.

### Statistical analysis

Statistical analyses were performed using GraphPad Prism. Comparisons between two groups were conducted using two-tailed, unpaired Welch’s t-tests to account for unequal variances. Data are presented as mean ± SEM unless otherwise indicated. P-values are provided and significant results (P < 0.05) are described with asterisks, with significance levels indicated as follows: ns, not significant; *P < 0.05; **P < 0.01; ***P < 0.001; and ****P < 0.0001. Sample sizes are indicated in the corresponding figure legends.

## Acknowledgments

This work was funded by grants from the NIH R01 DE017336 and NCI R01 CA140652 and NCI P01 CA269043 to P.M.L, NLM R01 grant LM014503 to N.A, NIH R01 AI177607 to Y.C., as well as an Academia Sinica career development award AS-CDA-112-L02 to KT. H.Y.T is supported by NCI R50 CA221838. Support for the Wistar Proteomics and Metabolomics Core Facility is provided by Cancer Center Support Grant P30 CA010815 to the Wistar Institute. The pcDNA3.1(+) Laccase2 MCS Exon Vector was a gift from Jeremy Wilusz (Addgene plasmid #69893).

## Data and code availability

All sequencing data generated in this study will be deposited in the Sequence Read Archive (SRA) and made publicly available upon publication. Custom analysis code will be made available upon publication. Accession numbers and repository links will be provided upon publication. Materials will be available from the corresponding authors upon reasonable request.

## Competing Interests

PML has served on advisory panels for GSK, Pfizer, Merck, Sanofi, Moderna and EletheraBio.

