## Supplementary Figures and Tables for "A viral noncoding RNA rewires the host transcriptome through trans-splicing"

### Supplementary Figures

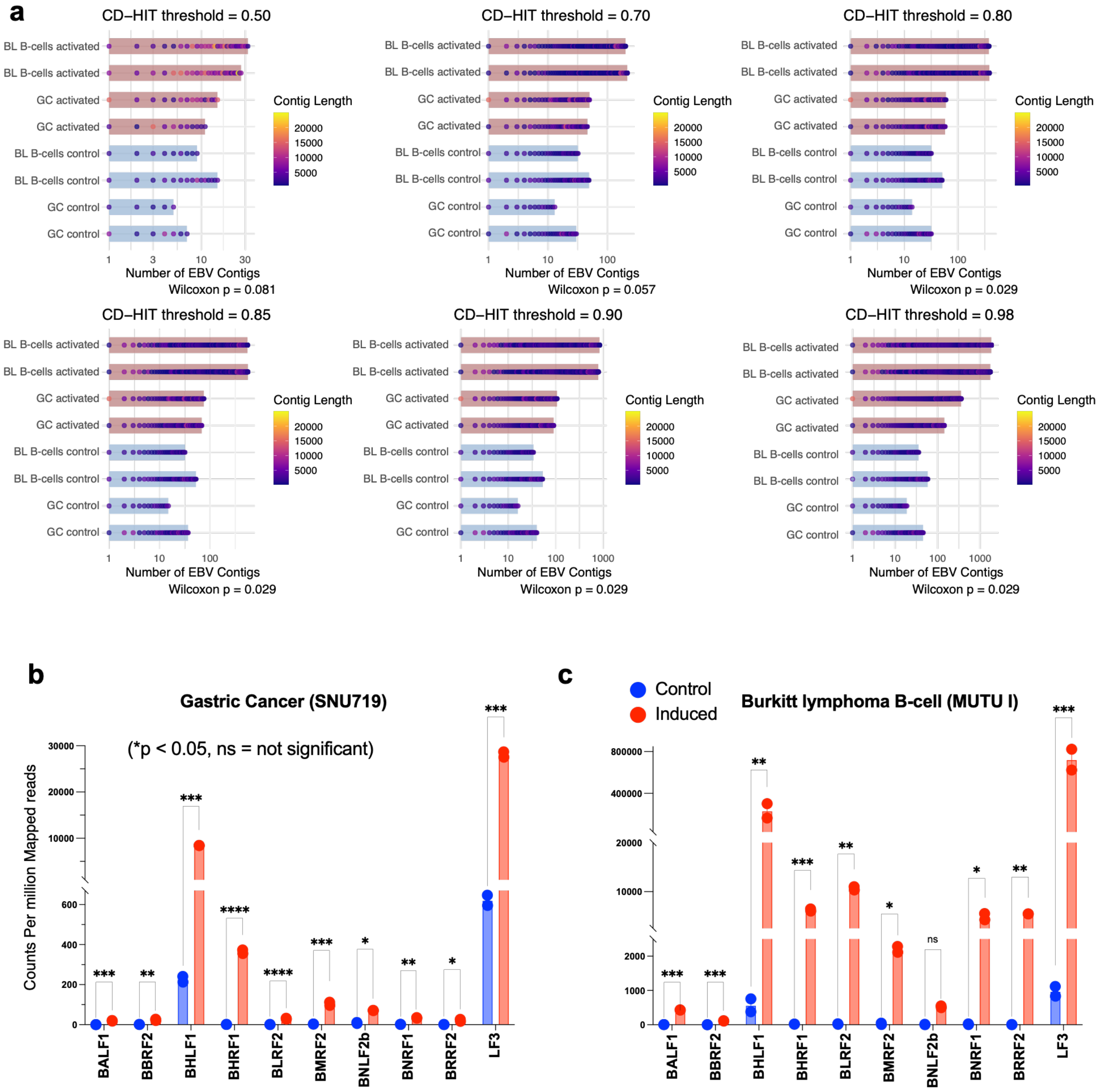

**Figure S1. Increased EBV transcriptional diversity following lytic induction is robust across contig clustering parameters. (a)** The number of distinct EBV transcript contigs identified in lytically activated and control samples across six contig clustering parameter settings. Bars show total contig counts for each sample, with individual points representing contigs and color indicating relative abundance. Across parameter settings, lytically activated GC (SNU719) and BL B-cell (MUTU I) samples consistently showed increased transcript diversity relative to their corresponding controls. **(b),(c)** Read-mapping abundance across EBV genes in latent/control (blue) and lytically activated (red) samples, expressed as counts per million mapped reads (CPM), in GC (SNU719) and BL B-cell (MUTU I) models, respectively. Genes shown were identified as significantly differentially expressed between conditions by DESeq2.

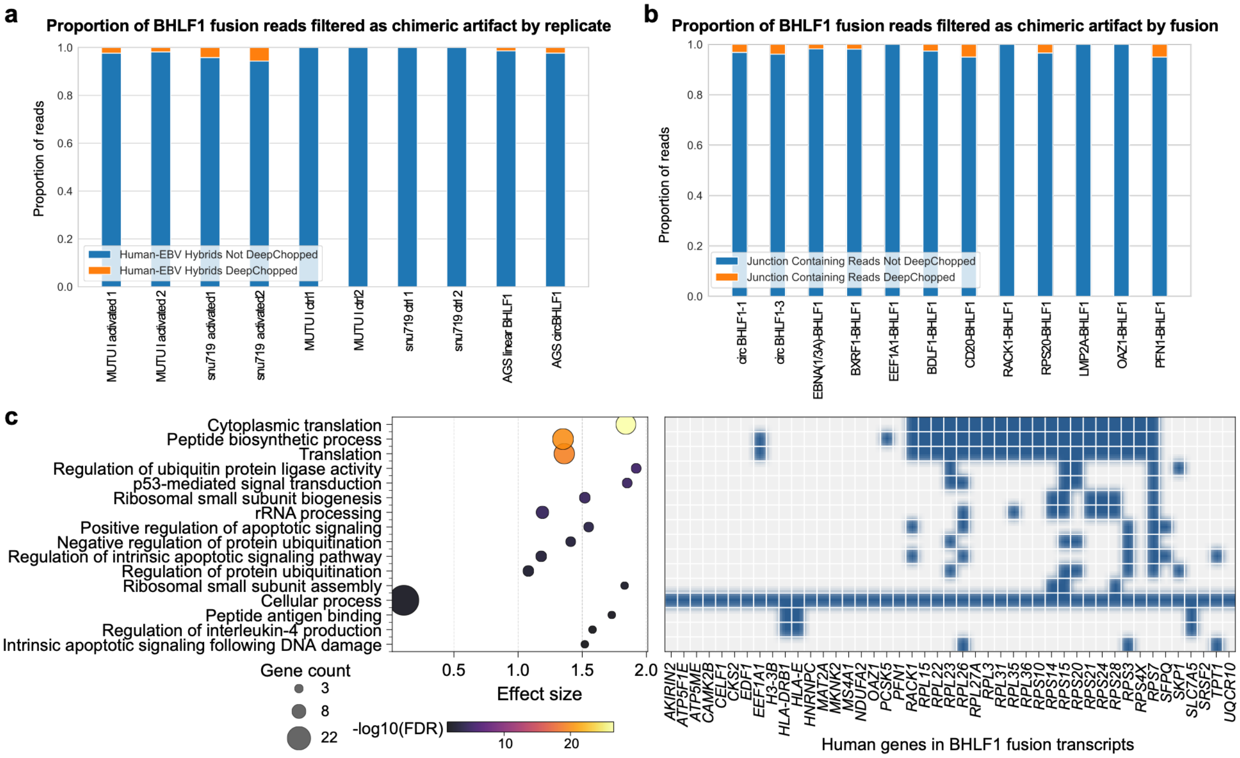

**Figure S2. Characterization and validation of non-canonical BHLF1 and LF3 transcripts.** **(a),(b)** DeepChopper analysis of *BHLF1*-containing human-EBV hybrid reads (a) and reads spanning the identified fusion junctions (b). Stacked bars show the fractions classified as DeepChopper-artifact (chopped, orange) and non-artifact (blue), supporting that the identified fusion transcripts are unlikely to result from Oxford Nanopore sequencing artifacts. **(c)** Pathway enrichment analysis of host genes involved in *BHLF1* fusions supported by at least five reads, using the intersection of genes found from contig mapping and secondary alignment approaches.

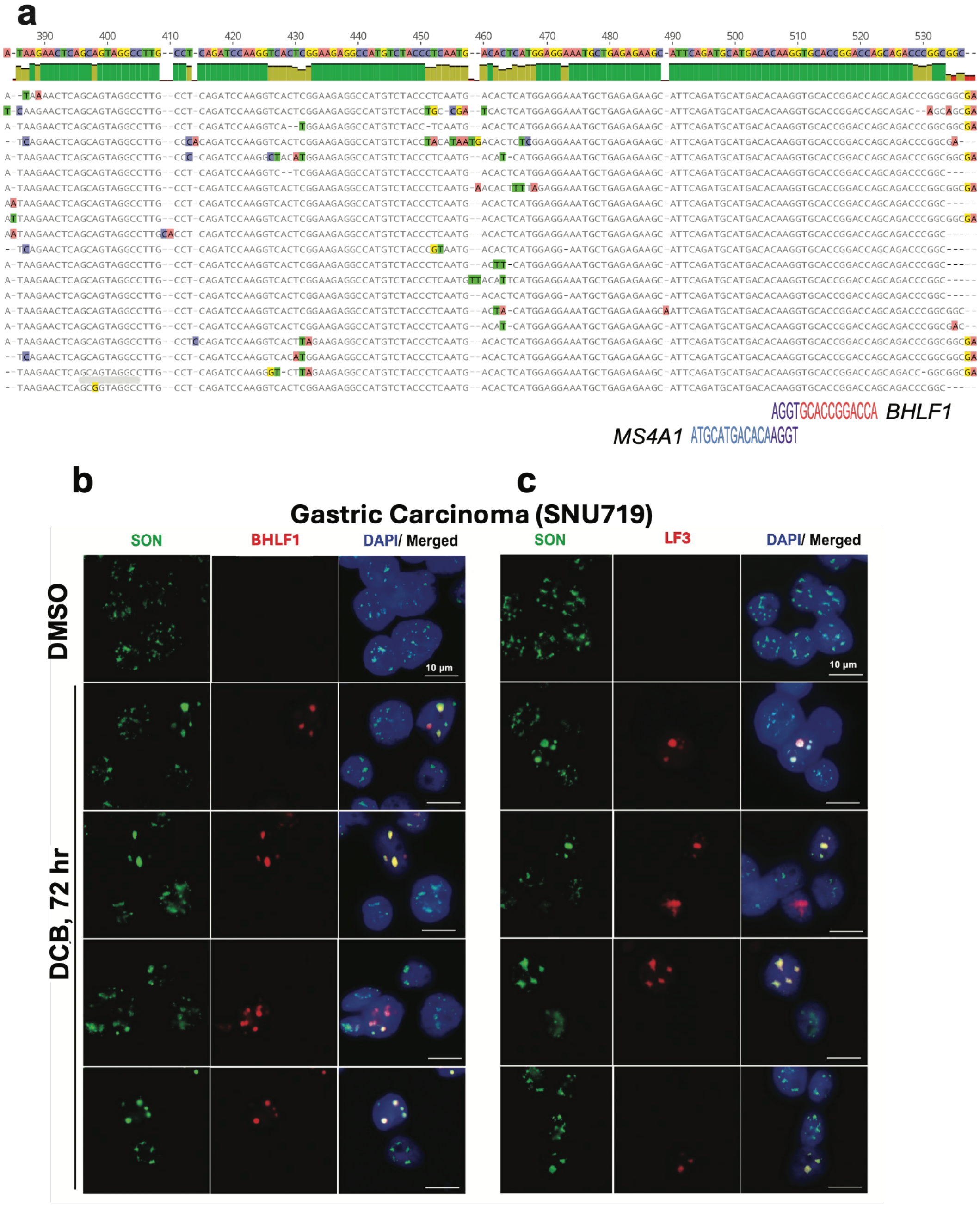

**Figure S3. MS4A1-*BHLF1* fusion reads and localization of *BHLF1* and LF3 RNAs to nuclear speckles. (a)** Alignment of representative *MS4A1* (CD20)-*BHLF1* fusion reads spanning the human-viral junction in lytically induced MUTU I cells. The consensus junction sequence is shown below, with MS4A1- and *BHLF1*-derived sequences indicated. **(b),(c)** Representative RNA-FISH and immunofluorescence images of SNU719 gastric carcinoma cells following DMSO control or lytic induction with decitabine (DCB) for 72 h. RNA-FISH probes targeting the GCrich repeat regions of (b) *BHLF1* or (c) LF3 are shown in red, the nuclear speckle marker SON in green, and nuclei stained with DAPI in blue. Merged images demonstrate localization of *BHLF1* and LF3 RNA signals with SON-positive nuclear speckles following lytic induction. Scale bars, 10 μm.

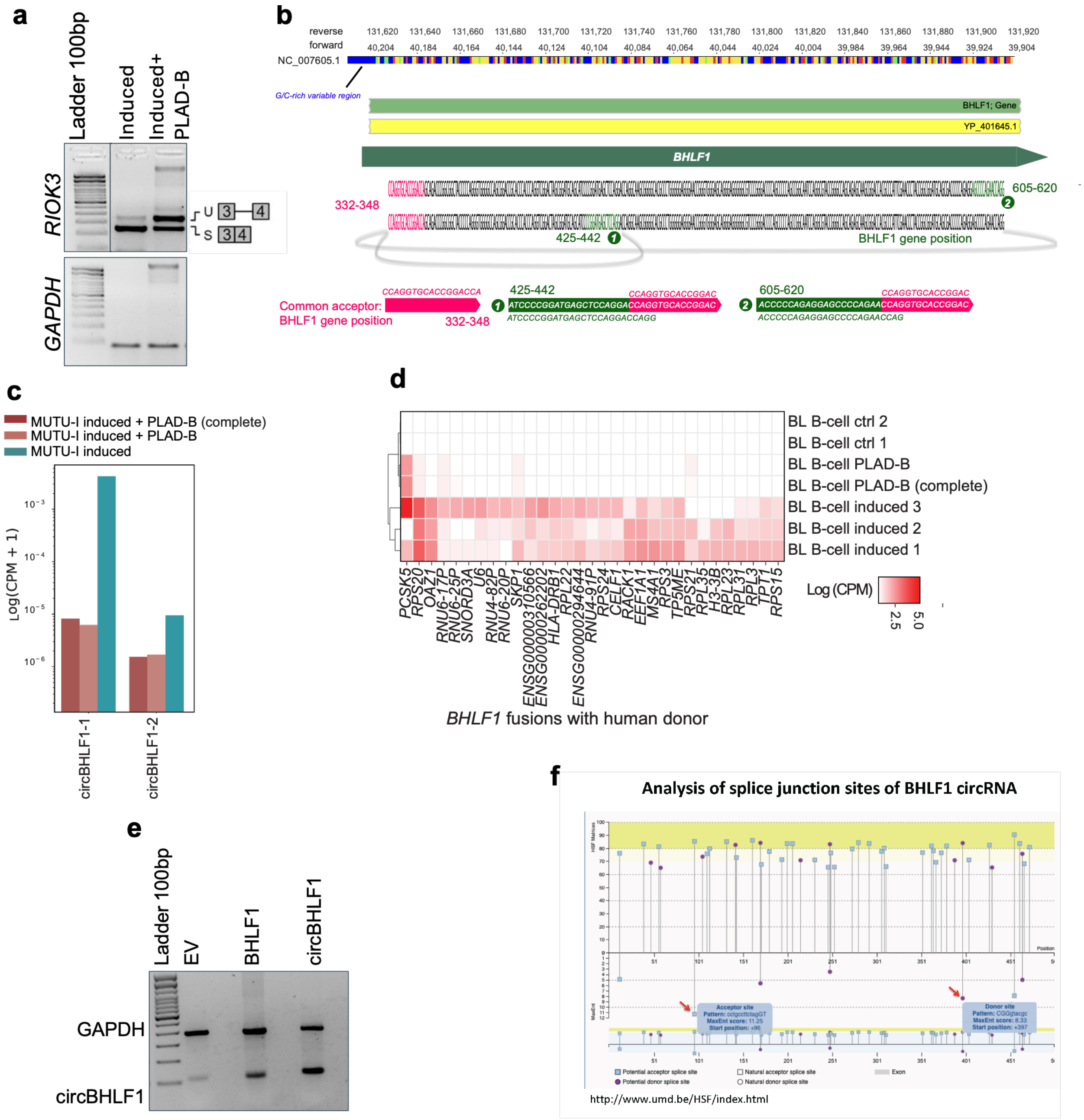

**Figure S4. *BHLF1* circularization and host-*BHLF1* fusion formation are spliceosome**

**dependent. (a)** RT-PCR analysis of RIOK3 intron retention in PLAD-B treated versus vehicle-treated, lytically reactivated MUTU I cells confirmed effective inhibition of SF3B1. Single-exon GAPDH amplification provided a splicing-independent normalization control **(b)** Detailed schematic of two circ*BHLF1* isoforms identified by back-splice junctions. Both isoforms use the same recurrent *BHLF1* splice acceptor site (magenta; *BHLF1* positions 332–348) but distinct donor sites (green; positions 425-442 and 605–620). **(c)** Abundance of the two circBHLF1 junctions in induced MUTU-I Burkitt lymphoma B cells, comparing untreated cells with cells treated with the splicing inhibitor PLAD-B for 72 hours. Oxford Nanopore sequencing (ONT) was performed using matched sequencing depths by stopping runs after 5 hours, with complete runs generating approximately 4-5 million reads for high-depth analysis. **(d)** Abundance of human-*BHLF1* fusion transcripts across control, lytically induced, and PLAD-B-treated BL B cells. **(e)** Multiplex RT-PCR validation of circBHLF1 expression using divergent primers in transfected EBV-negative AGS cells, GAPDH as internal control. **(f)** Splice-site prediction across the *BHLF1* back-splice region using Human Splicing Finder. Arrows indicate the predicted splice acceptor (+96; MaxEnt score, 11.25) and donor (+397; MaxEnt score, 8.33) used to design the circBHLF1 expression construct.

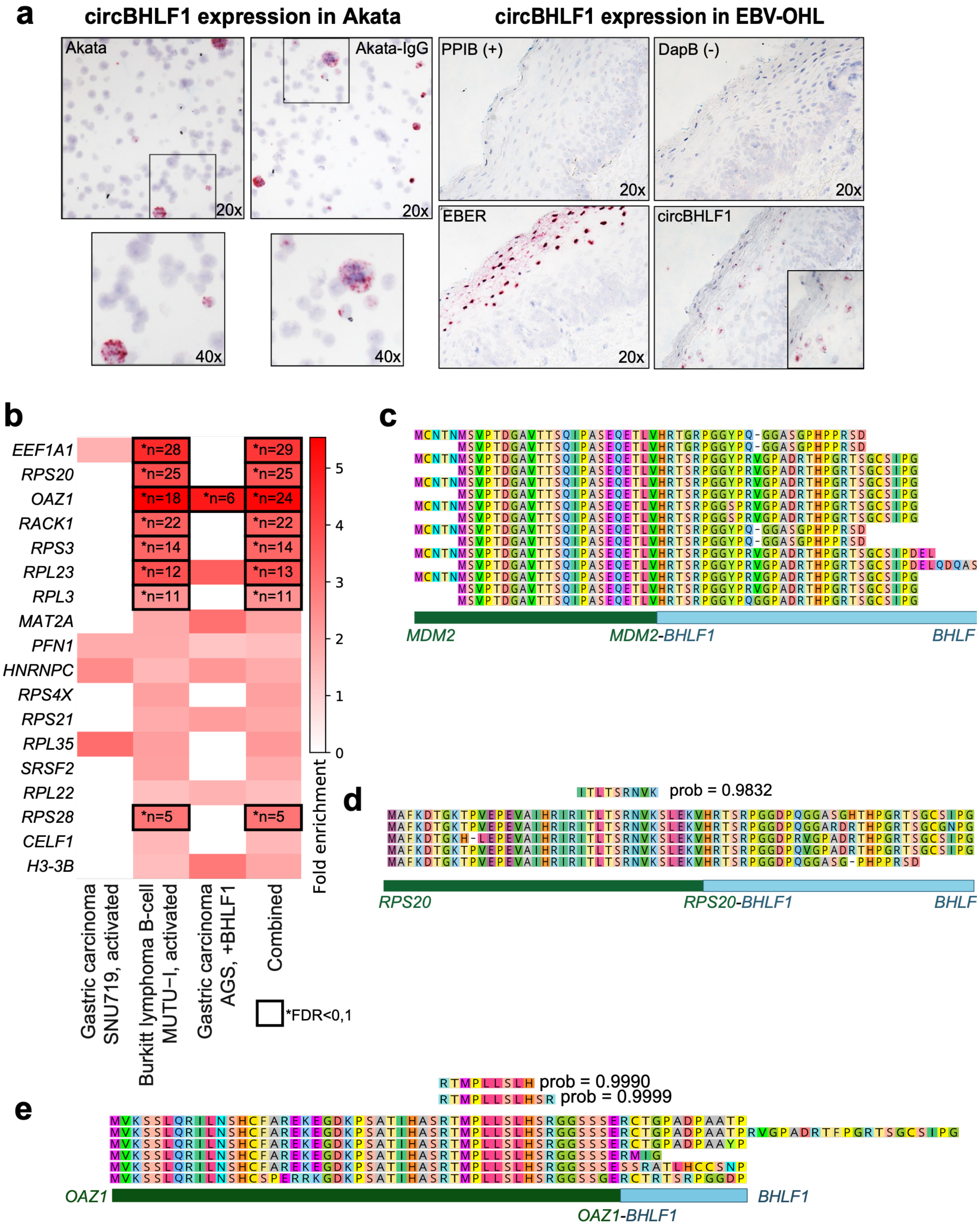

**Figure S5. ORF prediction and HLA-I peptide enrichment of *BHLF1*-human fusion transcripts. (a)** Left panel: BaseScope RNA in situ hybridization using a probe specific for the circBHLF1 back-splice junction in Akata cells, untreated or 24 h after anti-IgG-mediated lytic induction. Representative images are shown at 20× magnification with 40× magnification of the boxed regions. Right panel: BaseScope RNA in situ hybridization of oral hairy leukoplakia tissue (EBV-OHL). Serial sections were probed for PPIB (positive control), DapB (negative control), EBER, or the circBHLF1 back-splice junction. Representative images are shown at 20× magnification; inset shows circBHLF1 signal at higher magnification. **(b)** HLA-I peptide enrichment in host protein regions retained upstream of *BHLF1* trans-splicing sites. For each host-*BHLF1* fusion read with a predicted ORF, the retained host-encoded region was mapped to the corresponding human protein, and HLA-I-presented peptides mapping within this retained region were compared with those mapping to the downstream region excluded by trans-splicing. Numbers indicate the number of unique reads supporting the ORF. Asterisks indicate significant enrichment of HLA-I-presented peptides in the retained upstream region (one-sided binomial test; FDR $< 0.1$). **(c)-(e)**, Representative predicted protein products encoded by in-frame *BHLF1*-human fusion transcripts involving (c) MDM2, (d) RPS20, and (e) OAZ1. Each sequence represents the single continuous reading frame predicted from an individual fusion read; multiple sequences for the same human gene represent distinct observed fusion reads. Amino-acid sequence alignments from ORFs encoded by fusion transcripts show the human-derived coding sequence followed by the *BHLF1*-derived sequence encoded by the fusion. Schematics below each alignment indicate the human-derived (green) and *BHLF1*-derived (blue) portions of the predicted fusion proteins. MHC-I presented peptides are indicated above the sequences in which they are detected with their respective HLA immunopeptidomics detection probabilities.

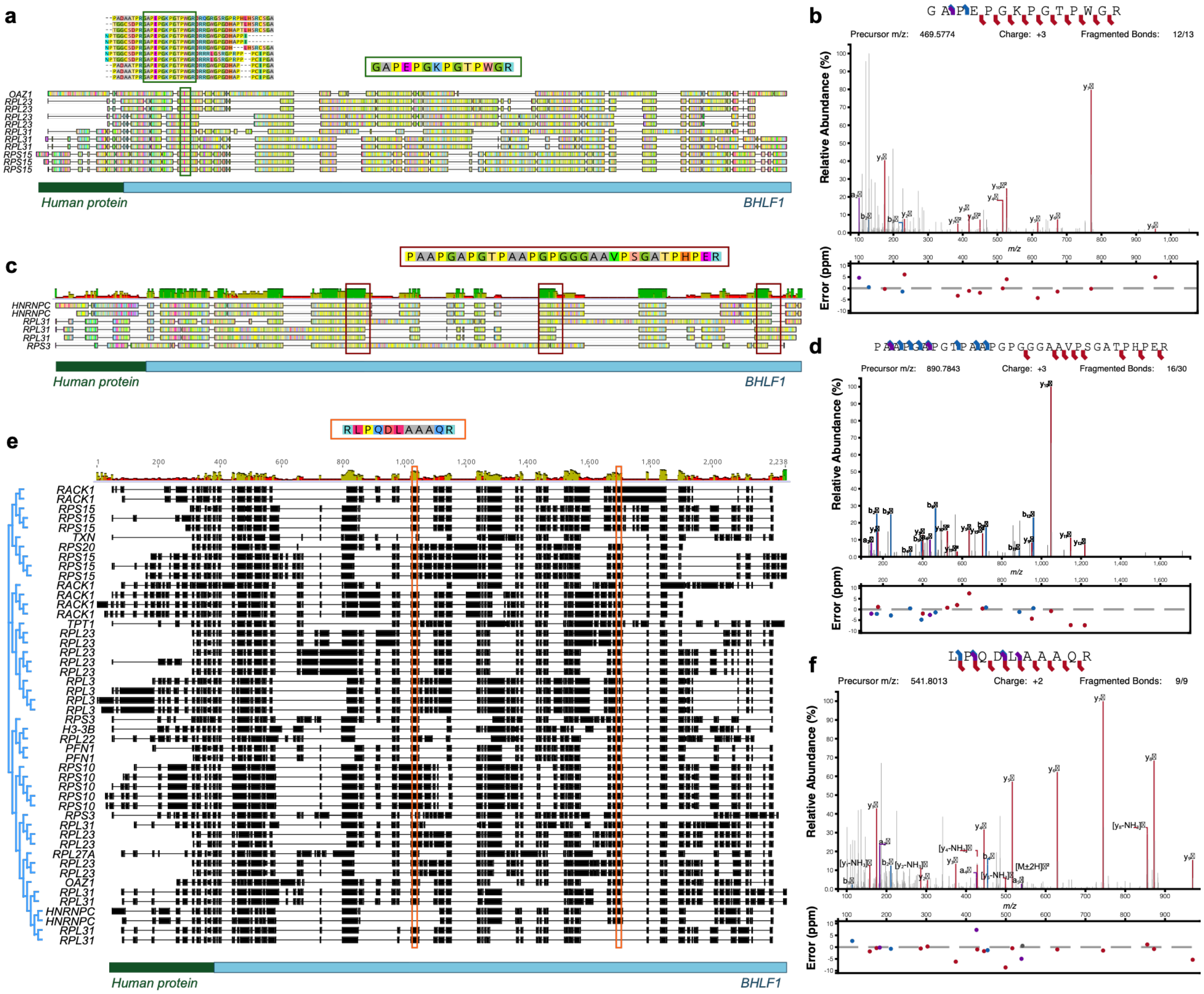

**Fig. S6. Predicted *BHLF1* translation products and proteomic detection of *BHLF1*-derived peptides found in these products.** **(a)**,**(c)**,**(e)**, Alignments of predicted *BHLF1* ORFs from different non-canonical *BHLF1* reads. Peptides detected by mass spectrometry are boxed, indicating their positions within the predicted *BHLF1* translation products. **(b)**,**(d)**,**(f)**, Tandem mass spectra supporting detection of the corresponding *BHLF1*-derived peptides, showing fragment-ion assignments and mass errors. The detected peptides are GAPEPGKPGTPWGR, PAAPGAPGTPAAPGPGGGAAVPSGATPHPER, and LPQDLAAAQR, respectively.

### Supplementary Tables

**Supplementary Table S1. RT-PCR/RT-qPCR and mutagenesis primer sequences.** All primer sequences are listed 5′ to 3′. Divergent primers were used for circBHLF1back-splice junction detection by RT-PCR. Mutagenesis primers were used with the Q5 Site-Directed Mutagenesis Kit (NEB, E0554S). Fwd, forward primer; Rev, reverse primer. CDS, Coding DNA Sequence.

| Primer name | Sequence 5′→3′ | | Purpose |
| --- | --- | --- | --- |
| **circBHLF1 back-splice validation — divergent primers** | | | |
| circBHLF1-div-Fwd | *CCAGAGGAGCCCCAGAAC* | | circBHLF1 detection |
| circBHLF1-div-Rev | *ATGCTGCATCCGCTAGTCC* | | circBHLF1 detection |
| GAPDH - Fwd | *GATTCCACCCATGGCAAATTC* | | Normalization control |
| GAPDH - Rev | *GTCATGAGTCCTTCCACGATAC* | | Normalization control |
| **SF3B1 inhibition control — RIOK3 intron retention** | | | |
| RIOK3-Exon 3-Fwd | *CCAGTGACCTTATGCTGGCTCAGAT* | | SF3B1 inhibition readout |
| RIOK3-Exon 4-Rev | *GGTCTGTAGGGATCATCACGAGTA* | | SF3B1 inhibition readout |
| **Reference gene** | | | |
| GAPDH-Fwd | *TGGTCACCAGGGCTGCTT* | | Normalization control |
| GAPDH-Rev | *AGCTTCCCGTTCTCAGCCTT* | | Normalization control |
| RT-qPCR primers | | | |
| MS4A1(CD20)-CDS- Fwd | *AGAGCTCACACACCATATATTAAC* | | Amplification of MS4A1 (CD20) CDS |
| MS4A1(CD20)-CDS- Rev | *GAAGGCAAAGATCAGCATCAC* | | Amplification of MS4A1 (CD20) CDS |

| Primer name | Sequence 5′→3′ | | Purpose |
| --- | --- | --- | --- |
| GAPDH-Fwd | *AGGTGAAGGTCGGAGTCA* | | Reference gene for qPCR normalization |
| GAPDH-Rev | *GAACATGTAAACCATGTAGTTGAGG* | | Reference gene for qPCR normalization |
| **Site-directed mutagenesis primers (Q5 Kit, NEB E0554S)** | | | |
| Mut1-Fwd | *AGGCAGGGATTAATTTCTGCATAAAATAA* | | |
| Mut1-Rev | *GAACTTGTACCCGGACCAGCAGACCCGG* | | Mutant #1 — 10 nt substitution |

**Supplementary Table S2. TaqMan RT-qPCR assay sequences.** Custom TaqMan assays were designed to specifically detect fusion junction sequences identified by long-read RNA sequencing. All probes are dual-labeled with a 5′-6-FAM reporter dye, an internal ZEN™ quencher, and a 3′-IBFQ quencher. Assays were performed on a QuantStudio 7 Flex system using TaqMan™ Universal PCR Master Mix (Thermo Fisher Scientific, 4304437); undetermined Ct values were assigned a value of 40 for downstream analyses.

| Assay name | Forward primer 5′→3′ | Reverse primer 5′→3′ | Probe 5′→3′ (-6-FAM / ZEN /-IBFQ |
| --- | --- | --- | --- |
| *CD20-BHLF1* fusion | *TGGAGGAAATGCTGAGAGAAG* | *ATGCTGCATCCGCTAGTC* | *CACAAGGTGCACCGG* |
| *MDM2–BHLF1* fusion | *ACCTCACAGATTCCAGCTTC* | *ATCCGCTAGTCCGACCT* | *AACAAGAGACCTGGTGCACCG* |

**Supplementary Table S3. *BHLF1* Junctions used for quantification with precise sequence matching.** Junction sequences and their reverse complements were used to identify and count reads containing each junction by exact sequence matching. Each junction was verified to contain a unique *BHLF1* acceptor sequence and a unique donor sequence representing the corresponding donor transcript

| Sequence forward | Junction annotation | reverse complement |
| --- | --- | --- |
| ATCCCCGGATGAGCTCCAGGACCAGGTGCACCGGAC | *circ BHLF1-1* | GTCCGGTGCACCTGGTCCTGGAGCTCATCCGGGGAT |
| AGCCCCAGAACCAGGTGCACCGGACCA | *circ BHLF1-2* | TGGTCCGGTGCACCTGGTTCTGGGGCT |
| CCGTCTCCTTTAAGGTGCACCGGACCA | *EBNA3A-BHLF1* | TGGTCCGGTGCACCTTAAAGGAGACGG |
| TTGGCAAAAAGGTGCACCGGACCA | *BXRF1-BHLF1* | TGGTCCGGTGCACCTTTTTGCCAA |
| GGCTTCACTGCTCAGGTGCACCGGACCA | *EEF1A1-BHLF1* | TGGTCCGGTGCACCTGAGCAGTGAAGCC |
| GAAGAGCGAGGTGCACCGGACCA | *BDLF1-BHLF1* | TGGTCCGGTGCACCTCGCTCTTC |
| ATGCATGACACAAGGTGCACCGGACCA | *CD20-BHLF1* | TGGTCCGGTGCACCTTGTGTCATGCAT |
| GACAAGCTGGTCAAGGTGCACCGGACCA | *RACK1-BHLF1* | TGGTCCGGTGCACCTTGACCAGCTTGTC |
| AATCCTTGGAAAAGGTGCACCGGACCA | *RPS20-BHLF1* | TGGTCCGGTGCACCTTTTCCAAGGATT |
| GCGGGCAGAGGAAGGTGCACCGGACCA | *LMP2A-BHLF1* | TGGTCCGGTGCACCTTCCTCTGCCCGC |
| GCAGCAGTGAGAGGTGCACCGGACCA | *OAZ1-BHLF1* | TGGTCCGGTGCACCTCTCACTGCTGC |

| | | |
|---|---|---|
| ATCACGCCAGCTGAGGTGCACCGGACCAG | *PFN1-BHLF1* | CTGGTCCGGTGCACCTCAGCTGGCGTGAT |

### Extended Data Legends

**Extended Data 1.** Sequence of the modified Laccase2 circular RNA expression vector. Complete plasmid sequence of pcDNA3.Laccase2 (AA mut; plasmid #4444), containing two nucleotide substitutions introduced to disrupt cryptic splice donor sites within the Laccase2 introns.

**Extended Data 2.** Sequence of the circBHLF1 expression construct. Complete plasmid sequence of pcDNA3.Laccase2.circBHLF1 (plasmid #4445), containing the BHLF1 sequence spanning its endogenous back-splice acceptor and donor sites, flanked by modified Laccase2 introns to promote circularization.

**Extended Data 3.** Host BHLF1 fusion partners and their transcript characteristics. Cell-type-specific host genes classified as BHLF1 fusion partners in MUTU-I, SNU-719, and AGS cells, together with their corresponding transcript characteristics used in the fusion partner selection analysis (Fig. 5b).
